# SOX4 Drives DBN1-Dependent Cytoskeletal Remodeling and Dissemination in Ovarian Precancerous Lesions

**DOI:** 10.64898/2026.12.01.770258

**Authors:** Jayaprakash Mandal, Brielle Hayward-Piatkovskyi, Tu-Yung Chang, Md Masud Rana, Abigail Fennell, Nikita Sivakumar, Jude M. Phillip, Tian-Li Wang, Ie-Ming Shih

## Abstract

Ovarian high-grade serous ovarian carcinoma (HGSC) is clinically unique and aggressive because it arises from the precancer lesion, serous tubal intraepithelial carcinoma (STIC), on the mucosal surface of the fallopian tubes, where STIC cells are prone to detach and spread directly within the peritoneum. The mechanisms by which these STIC cells migrate out of the tube remain unclear. Spatial transcriptomic analyses of more than 165 tubal precancer lesions identify SOX4 upregulation in STICs that show a morphological propensity for dissemination and proliferation. Immunohistochemistry confirmed SOX4 was elevated in HGSCs and STICs with budding and detached surfaces but not in those with cohesive surfaces or in normal fallopian tube epithelium. SOX4 depletion in SOX4-expressing HGSC cells impaired their proliferation. Interestingly, acute induction of SOX4 expression suppressed tumor growth *in vitro* and *in vivo*, and sensitized ovarian cancer cells to proteotoxic challenge. After passing this acute phase, recovered cells with sustained SOX4 expression remodeled the redox program and enhanced clonogenic adaptation. SOX4 increased DBN1 expression, which, through actin filament remodeling, promotes filopodia formation, single-cell motility, migration, and invasion; these phenotypes were suppressed by DBN1 knockdown. DBN1 protein was enriched in budding and detached STIC cells and in HGSCs, while SOX4 and DBN1 expression were positively correlated. Collectively, SOX4-expressing STIC cells, after tolerating proteotoxic stress, were selected in DBN1-mediated tumor progression for cell detachment and motility, exemplifying dynamic adaptation upon overexpression of cancer-promoting genes.

**Graphical abstract:** 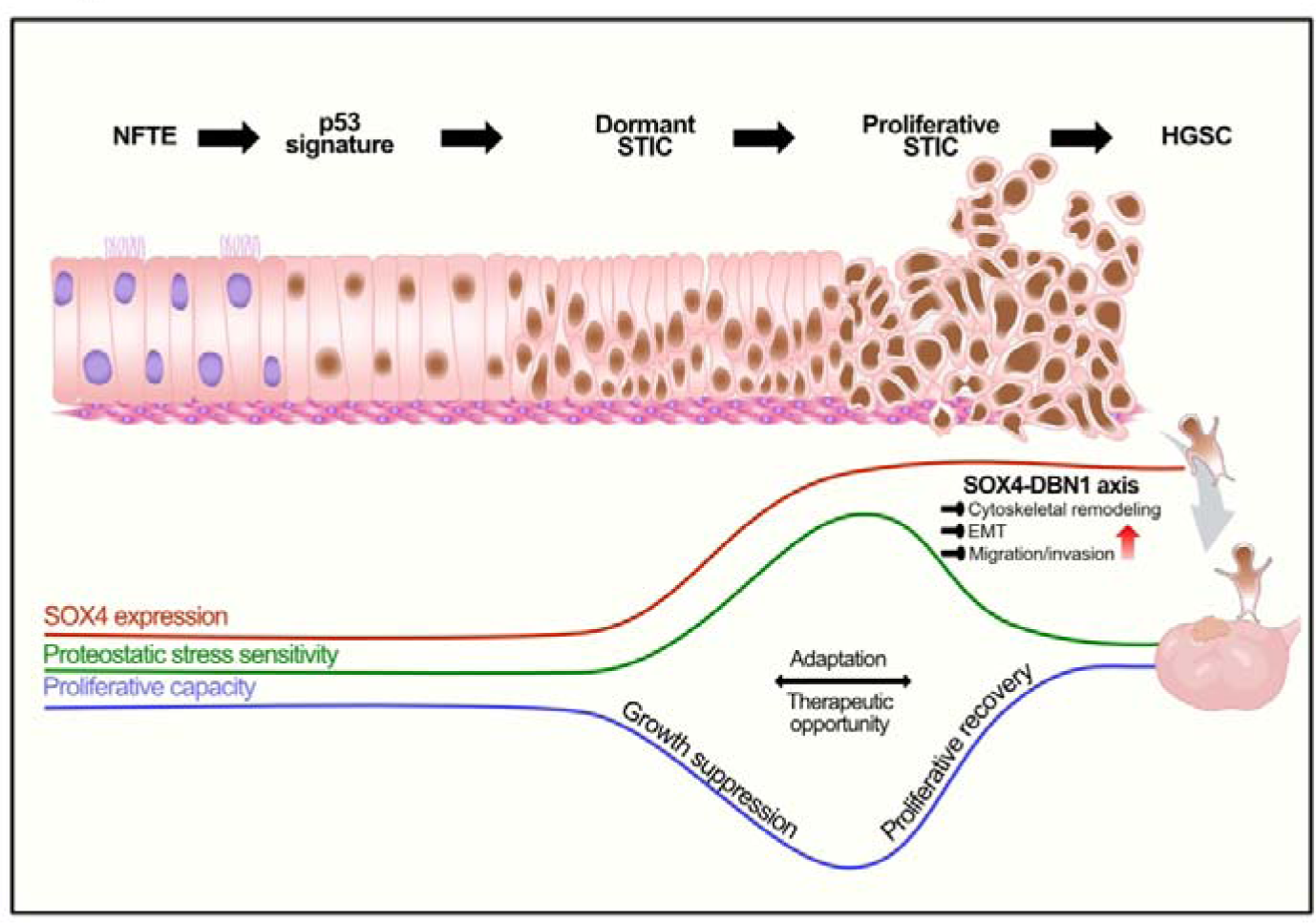

*Proposed model of SOX4-driven stress adaptation and invasive progression:* Schematic representation of progression from normal fallopian tube epithelium (NFTE) through p53 signature and serous tubal intraepithelial carcinoma (STIC) to high-grade serous carcinoma (HGSC). Increasing SOX4 expression is associated with an initial increase in sensitivity to proteotoxic stress and suppression of proliferative capacity, followed by adaptive recovery during sustained SOX4 expression. At later stages, activation of the SOX4–DBN1 axis is associated with cytoskeletal remodeling, epithelial–mesenchymal transition (EMT), and enhanced migration and invasion.

**Significance Statement:** This study reports a mechanism underlying how ovarian precancerous lesions directly disseminate from the fallopian tube mucosa to peritoneal organs, establishing advanced ovarian serous carcinomas. SOX4–DBN1 molecular axis promotes cytoskeletal remodeling and cellular invasion, and their expression can serve as surrogate markers for identifying potentially aggressive precursor lesions in salpingectomy specimens in women who may warrant close follow-up and monitoring of recurrent disease.

## Introduction

High-grade serous ovarian carcinoma (HGSC) is the most common type of ovarian epithelial malignancy and remains the leading cause of cancer-related mortality among gynecologic organs. The updated paradigm for HGSC genesis posits that most develop through a stepwise progression from fallopian tube epithelial clones that initially harbor *TP53* mutations, followed by the accumulation of aneuploidy, shortened telomeres, and activation of proliferative programs, culminating in serous tubal intraepithelial carcinoma (STIC), the immediate precursor lesion of HGSC(1). Because the fallopian tubes open freely into the pelvic or peritoneal cavity and STICs are located on the mucosal surface of the fallopian tube, once they detach *in situ*, STIC cells can readily access this cavity and disseminate to peritoneal tissues, including the ovaries and omentum. Thus, the progression of HGSCs does not appear to follow the conventional pattern seen in organs such as the gastrointestinal tract, pancreas, endometrium, and prostate, where *in situ* lesions breach the basement membrane and invade the underlying stroma to establish invasive cancer before metastasizing to distant sites. This feature highlights the unique biology of HGSC and explains why HGSCs are usually presented in advanced stages and sometimes spare the ovarian tissues, making it a disseminated disease when symptoms occur.

Therefore, elucidating the molecular mechanisms underlying the decohesion and detachment of STIC or incipient HGSC cells, as well as the increased cellular fitness against anoikis, is a critical research topic. In this study, we address this question by analyzing spatial transcriptomic data from a relatively large cohort of tubal precursor lesions and prioritize SOX4, a gene encoding SRY-box transcription factor 4, based on its significant upregulation not only in HGSCs but also in STICs, especially those STICs showing BLAD morphology (budding, loosely attached, or detached cells)(2).

SOX4 is a transcription factor that orchestrates transcriptional networks regulating cell fate, differentiation, invasion, immune evasion, and cellular plasticity (3–5). It is frequently overexpressed in human cancers, and elevated expression has been associated with advanced disease, metastasis, and poor clinical outcomes(6–9). Mechanistically, SOX4 promotes tumor progression through EZH2-dependent epithelial–mesenchymal transition (EMT), TGF-β-associated transcriptional regulation, and direct activation of pro-invasive genes such as TMEM2 and CXCR7(8, 10–12). Recent work has also linked SOX4 to actin cytoskeletal remodeling and filopodia formation(13), suggesting its role in cell motility, invasion, and dissemination of ovarian cancer cells.

In this study, we investigated the role of SOX4 in the initiation of ovarian cancer, focusing on phenotypic changes following SOX4 expression manipulation. SOX4 was elevated in STIC and HGSC, and its depletion impaired proliferation and clonogenic growth. By contrast, acute SOX4 overexpression paradoxically suppressed growth before adaptive recovery during sustained expression. Acute SOX4 elevation also sensitized ovarian cancer cells to proteotoxic stress. This study also provides new evidence that an actin-binding protein, DBN1, which encodes Drebrin 1, mediates SOX4-induced motility and invasion. Together, these findings identify SOX4 as a regulator of adaptive stress responses and of DBN1-dependent invasive remodeling, which may facilitate STIC dissemination.

## Materials and methods

### Cell Lines, culture conditions, and reagents

Fallopian tube (FT) epithelial cell lines, FT194 RRID: CVCL_UH58, FT241, FT282 RRID: CVCL_A4AX, FT33shP53, and epithelial ovarian cancer cell lines, OVCAR8 RRID: CVCL_1629, OVCAR3 RRID: CVCL_0465, SKOV3 RRID: CVCL_0532, PEO1 RRID: CVCL_2686, PEO4 RRID: CVCL_2690, UWB1.289 RRID: CVCL_B079, and UWB1.289+BRCA1 RRID: CVCL_B078 were used in this study. FT cell lines were cultured in DMEM/F-12 (Gibco, Cat. No. 11320033) medium, whereas EOC cell lines were cultured in RPMI medium (Gibco, Cat. No. 11875093) supplemented with 10% FBS and 1% Pen/Strep. Cells were cultured at 37°C in a humidified atmosphere containing 5% CO₂ and were routinely monitored for mycoplasma contamination using the mycoplasma detection kit (ATCC, 30–1012K). Doxycycline-inducible SOX4-expressing OVCAR8 cells were generated using a pInducer21-SOX4 construct, and independent clones, including iSOX4-C2 and iSOX4-C6, were established for subsequent experiments. For long-term SOX4 induction, these clones were treated with 100ng/ml doxycycline over 1 month or 4 months (chronic induction). For V5- or Flag-tagged SOX4 or DBN1 expression, FT33shP53 and FT194 cells were transduced with a third-generation lentiviral construct generated by GenScript. The GLV3-TRE2-EGFP-EFS-rtTA-ad-PGK-Puro vector was modified by replacing the EGFP coding sequence with SOX4-V5 or DBN1-flag, generating a doxycycline-inducible SOX4-V5 or DBN1-flag expression construct. Transduced cells were selected with puromycin at 2-10 μg/mL. Expression levels of SOX4 or DBN1 proteins were optimized using Western blot. The information on other reagents was listed: Doxycycline (Cat. No. HY-N0565), tunicamycin (Cat. No. HY-A0098), MG132 (Cat. No. HY-13259), N-acetylcysteine (NAC)(Cat. No. HY-B0215), and Mito-TEMPO (Cat. No. HY-112879) were purchased from MedChemExpress (MCE). iSOX4: inducible SOX4; iDBN1: inducible DBN1; iSOX4-C2/C6: inducible SOX4 in C2 or C6 clone from OVCAR8 parental cell line.

### Cell viability and colony formation assays

Cell viability was assessed using the CellTiter-Blue® assay (Promega), as previously described(14). Cells were seeded at 1,000 cells per well in 96-well plates and cultured for 3– 5 days. On the final day, the culture medium was replaced with 100 µL of fresh medium, and 20 µL of CellTiter-Blue® reagent was added to each well. After incubation for 3–4 h, fluorescence was measured at an excitation wavelength of 579 nm and an emission wavelength of 584 nm. The colony formation assay was performed as previously described(14). Cells were seeded at 200–500 cells per well in 12-well plates and cultured for approximately 14 days, or until macroscopically visible colonies formed. Colonies were washed with PBS, fixed with 100% methanol for 10 min, and stained with 0.5% crystal violet for 10 min. After excess stain was removed by rinsing with tap water, the plates were air-dried. Clonogenic growth was quantified either by manual colony counting or by solubilizing the crystal violet stain with 10% SDS and measuring absorbance at 595 nm.

### Drug synergy analysis

Drug interactions between doxycycline and tunicamycin were evaluated using SynergyFinder. iSOX4-C2 and iSOX4-C6 cells were treated with concentration matrices of doxycycline (0–1.0 µg/mL) and tunicamycin (0–2.5 µg/mL). Cell viability data were analyzed with the Bliss independence and ZIP (zero interaction potency) models in SynergyFinder, and the resulting synergy landscapes and mean synergy scores were used to assess drug interactions.

### cDNA synthesis and quantitative RT PCR

Total RNA was isolated using the RNeasy Mini Kit (Qiagen, Cat. No. 74104) according to the manufacturer’s instructions. cDNA was synthesized using SuperScript™ VILO™ Master Mix (Invitrogen, Cat. No. 11755-050). Quantitative reverse transcription PCR (qRT-PCR) was performed using SsoAdvanced™ Universal SYBR® Green Supermix (Bio-Rad, Cat. No. 1725271). Relative mRNA expression was calculated using the 2^−ΔΔCt method, with APP used as the internal reference gene. The primer sequences used for qRT-PCR were as follows:

**SOX4 -F**: 5′-AAGATCATGGAGCAGTCGCC-3′

**SOX4 -R**: 5′-CGCCTCTCGAATGAAAGGGA-3′;

**NOX4 -F**: 5′-GCCAGAGTATCACTACCTCCAC-3′

**NOX4 -R**: 5′-CTCGGAGGTAAGCCAAGAGTGT-3′;

**DBN1 -F**: 5′-TTAGAAGCGGAAGAGGCCAA-3′

**DBN1 -R**: 5′-GATGCGACTCTTTCCTGCTG-3′;

**APP -F**: 5′-CCACAGAACATGGCAATCTG-3′

**APP -R**: 5′-TTTGGCACTGCTCCTGCT-3′.

### RNA sequencing and bioinformatic analysis

Total RNA was isolated from parental OVCAR8 cells and from iSOX4-C6 cells treated with or without doxycycline (100 ng/mL) for 24 h, with three independent biological replicates per condition. Poly(A)-enriched, strand-specific RNA-seq libraries were prepared and sequenced on an Illumina NovaSeq X Plus platform with 150-bp paired-end reads. Clean reads were aligned to the hg38 human reference genome using HISAT2 v2.2.1, and gene-level counts were generated using featureCounts v2.0.6. Differential expression analysis was performed using DESeq2 v1.42.0, with genes meeting |log2 fold change| ≥ 1 and adjusted p ≤ 0.05 considered differentially expressed. FPKM values were used for principal component and Pearson correlation analyses.

### siRNA-mediated knockdown

ON-TARGETplus SMARTpool siRNAs targeting human SOX4 (Dharmacon, Cat. No. L-011779-00-0005) and DBN1(Dharmacon, Cat. No. L-011841-00-0005) were used for transient gene silencing at final concentrations of 25 or 50 nM. Cells were cultured for 24 h before siRNA transfection using Lipofectamine™ RNAiMAX (Invitrogen) according to the manufacturer’s instructions. Knockdown efficiency was confirmed by Western blotting before subsequent functional assays were performed. The SOX4 SMARTpool comprised four siRNAs targeting 5′-GACCACCACUCGCUGUACA-3′, 5′-GACCCGAGCUGGUGCAAGA-3′, 5′-CGACAAGAUCCCUUUCAUU-3′, and 5′-GGCAAACGCUGGAAGCUGC-3′. The DBN1 SMARTpool comprised four siRNAs targeting 5′-GGAGGAGGCAGCAGCUAUU-3′, 5′-GGAUUAACCGAGAGCAGUU-3′, 5′-CCUCAAGCUUGCAGCAUCA-3′, and 5′-GGAGUUUGCCCAAUCGGAA-3′.

### Generation of iSOX4-C6 Xenograft

OVCAR8 iSOX4-C6 cells with doxycycline-inducible SOX4 expression were injected subcutaneously into both flanks of female nude mice (1 × 10^6 cells per injection; n = 14 mice; 6–8 weeks old). Once tumors became palpable, mice were randomized to receive either a control diet or doxycycline-containing Rodent Diet (2018; Inotiv). Doxycycline-containing pellets were replaced weekly. After 2 months, mice were euthanized, tumors were excised and weighed, and tumor weights were compared between groups. All animal procedures were approved by the Institutional Animal Care and Use Committee (IACUC).

### Immunohistochemistry

Archived formalin-fixed and paraffin-embedded (FFPE) tissues were retrieved from the Department of Pathology, Johns Hopkins Hospital, and included human fallopian tube, serous tubal intraepithelial carcinoma (STIC), and HGSC specimens. This study was approved by the institutional ethics committee and was performed as previously described(2). Immunohistochemistry was performed using an established protocol (15, 16). Briefly, FFPE tissue sections were deparaffinized, rehydrated, and subjected to heat-induced antigen retrieval. For SOX4 staining, antigen retrieval was performed in Tris-EDTA buffer (pH 9.0) and sections were incubated overnight at 4°C with SOX4 antibody (Abcam, Cat. No. ab243041, RRID: AB_3083741,1:500) or DBN1 antibody (Abcam, Cat. No. ab11068, RRID: AB_2230303; 1:300). Appropriate ImmPRESS HRP anti-mouse or anti-rabbit IgG polymers (Vector Laboratories) were used for detection, and immunoreactivity was visualized using ImmPACT DAB Peroxidase Substrate (Vector Laboratories, Cat. No. SK-4105). Immunoreactivity was evaluated using the H-score, which integrates staining intensity and the proportion of positively stained cells.

### Single-cell motility analysis

C20, C21, and C24 ovarian carcinoma cells were maintained in culture as described above. 24 hours prior to imaging, 1250 cells per well were seeded into a 24-well glass-bottom plate (Cellvis, P24-1.5H-N). Wells were coated with 50 ug Collagen-I (Corning), and cells were allowed to adhere overnight. For doxycycline induction, 6 hours prior to imaging, doxycycline was added to the culture media at 0 ng/mL, 50 ng/mL, or 100 ng/mL. For cell lines C21 and C24, which were maintained in RPMI supplemented with 100 ng/mL doxycycline, the doxycycline concentration was adjusted to 100 ng/mL, 150 ng/mL, and 200 ng/mL. 1-2 hours prior to imaging, cells were labeled with CellTracker Green CMFDA (ThermoFisher Scientific) to visualize cells and SPY555-DNA (Cytoskeleton Inc.) to visualize nuclei. Fluorescence live-cell imaging for cell motility was performed using a Leica Stellaris 5 confocal microscope. Images were acquired every 5 min for a total of 12 hours at 1024×1024 scanning resolution. Cells were segmented using CellProfiler(17). Following segmentation, cell centroid movements were tracked using Trackpy, a Python package based on the Crocker-Grier algorithm, to classify cell trajectories for 30 successive frames (i.e., 2.5 hours). These trajectories were later used to assess motility behaviors. We analyzed 1,668 trajectories. We split the 12-hour trajectories into 2.5-hr segments for analysis. From each trajectory, we computed features describing the cell and angular displacement distributions. We performed feature selection by running factor analysis to determine the number of factors that captured a cumulative explained variance of 75% (the elbow of the variance vs. factor plot). We then performed *k-*means clustering on the selected feature space to identify emergent motility behaviors with similar motility features.

### PROTEOSTAT protein aggregation assay

Protein aggregation was assessed using the PROTEOSTAT® Protein Aggregation Assay (Enzo Life Sciences, Cat. No. ENZ-51035-K100). SOX4 expression was induced with doxycycline for 48 h, and tunicamycin (MedChemExpress [MCE], Cat. No. HY-A0098) was added during the final 24 h. Cells were stained with PROTEOSTAT reagent at a 1:6000 dilution per the manufacturer’s instructions and analyzed on a CytoFLEX S flow cytometer (Beckman Coulter). Fluorescence was acquired in the PE channel (PROTEOSTAT). Data were analyzed using CytExpert software, and protein aggregation was quantified as the mean fluorescence intensity (MFI) of PROTEOSTAT staining.

### Dataset and statistical analysis

We used the Ovarian Precancer Atlas, consisting of both transcriptomic and aneuploidy data (2), (18, 19) to inquire into the mRNA expression levels and DNA copy numbers at different chromosomal arms across NFT, STILs, STICs, and HGSCs: https://ovarian-precancer-atlas.gynecologycancer.org. Statistical analyses were performed using GraphPad Prism. Comparisons between two groups were performed using a two-tailed unpaired Student’s t-test, unless otherwise indicated. Data are presented as mean ± SEM or SD, as specified. Experiments were performed in triplicate. The association between SOX4 and DBN1 expression was evaluated using Pearson correlation analysis(20). UALCAN provides gene-gene correlation analyses from the TCGA dataset and reports Pearson correlation coefficients for gene pairs. Statistical significance was defined as p < 0.05 (*), p < 0.01 (**), p < 0.001 (***), and p < 0.0001 (****).

## Results

### SOX4 is upregulated in high-grade serous ovarian carcinoma and its precursor lesion

Our recent spatial transcriptomic study characterized broad molecular changes across normal fallopian tube epithelium (NFT), STIC, and HGSC(2). Using this dataset, we identified SOX4 as a cancer-associated gene preferentially expressed in both STICs and HGSCs compared with normal fallopian tube epithelium (Fig. 1A and B). Furthermore, we found that an increase in DNA copy number on the chromosomal arm harboring 6p22.3, where the *SOX4* gene is located, was frequently observed in 47% of STICs and 50% of HGSCs (Fig. 1E and Fig. 1S). DNA methylation analysis revealed no evidence of hypomethylation at the *SOX4* promoter or enhancer regions (data not shown). These findings suggest that DNA copy-number gain, rather than promoter or enhancer hypomethylation, may contribute to *SOX4* upregulation in a subset of STICs and HGSCs. We next validated SOX4 protein expression in tissue specimens from fallopian tube precancer lesions of different types. Immunohistochemistry showed significantly higher SOX4 expression in STICs and HGSCs than in NFT samples (Fig. 1C). Representative images showed that nuclear SOX4 immunoreactivity was intense in STIC areas, whereas it was undetectable or very faint in their adjacent non-neoplastic fallopian tube epithelium, further highlighting the enrichment of SOX4 within the precursor lesions (Fig. 1D). Prominent nuclear SOX4 expression was also observed in HGSCs in cases. Together, these findings confirmed a potential role for SOX4 in the development of STICs and provided a rationale for investigating its molecular contribution to HGSC tumor progression.

**Fig. 1.**
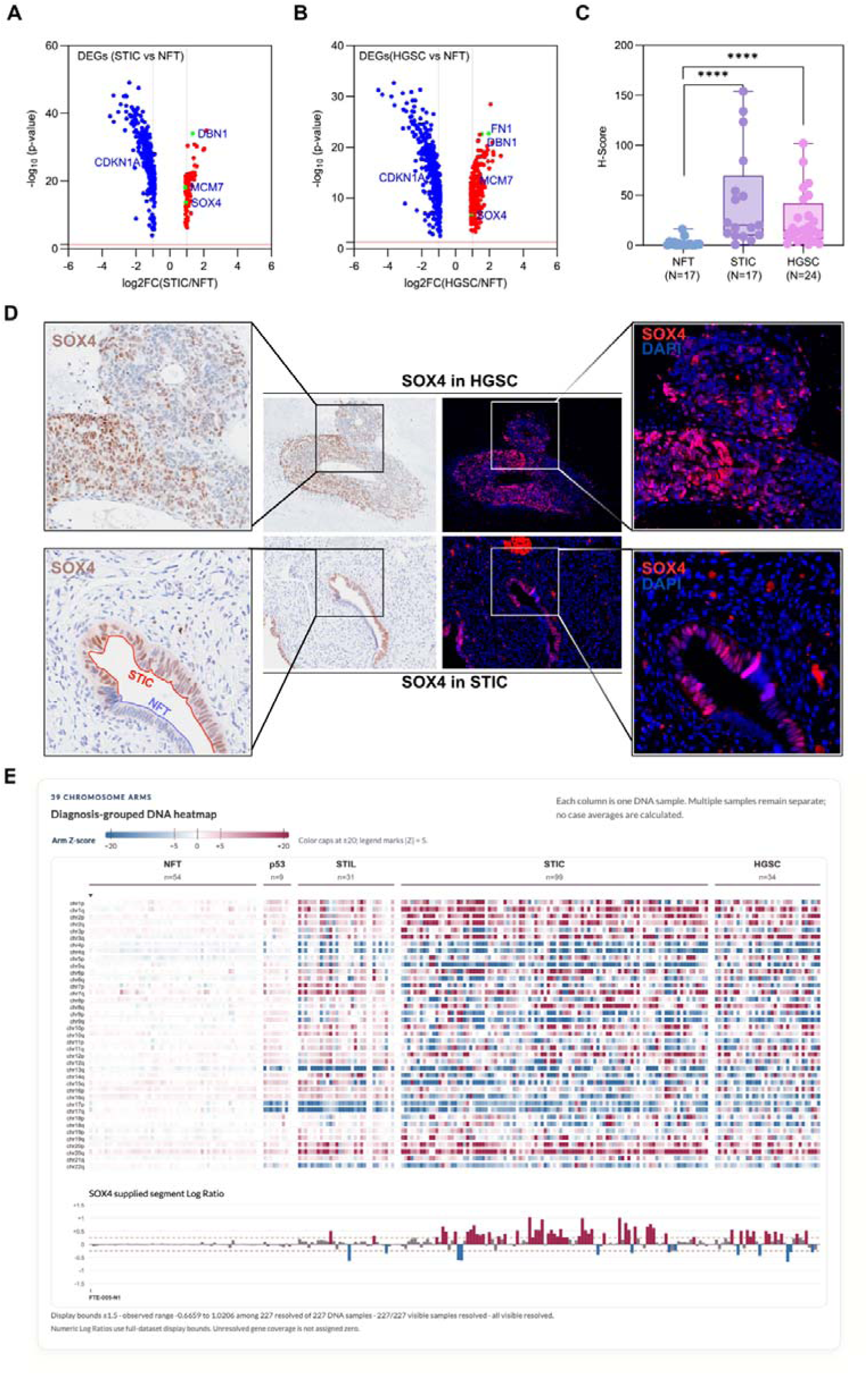
SOX4 is upregulated in STIC and HGSC tissues. (A, **B)** Volcano plots showing differentially expressed genes (DEGs) in serous tubal intraepithelial carcinoma (STIC) versus normal fallopian tube (NFT) **(A)** and high-grade serous carcinoma (HGSC) versus NFT **(B)**. Upregulated and downregulated genes are shown in red and blue, respectively. Selected DEGs, including SOX4, DBN1, MCM7, CDKN1A, and FN1, are indicated. **(C)** Quantification of SOX4 protein expression by immunohistochemical H-score in NFT (n = 17), STIC (n = 17), and HGSC (n = 24) human tissue specimens. **(D)** Representative immunohistochemical and immunofluorescence images of SOX4 in HGSC (upper panels) and STIC (lower panels). The STIC immunohistochemical/immunofluorescence image includes adjacent NFT epithelium. Immunofluorescence shows SOX4 in red and nuclei counterstained with DAPI in blue. Boxed regions are shown at higher magnification. ****P < 0.0001. **(E)** DNA copy-number gain at chromosome 6p22.3, encompassing *SOX4*, was detected in STICs and HGSCs, but was rare in STILs; and absent in p53 signatures and normal fallopian tube epithelium (NFT).

### Phenotypes after SOX4 depletion or induction

Given the sustained elevation of SOX4 in STICs and HGSCs, we next examined the functional consequences of altering SOX4 expression in fallopian tube (FT) and ovarian cancer (OVCA) cell models. SOX4 protein was detected across a panel of FT and OVCA cell lines, with variable expression levels (Fig. 2A). Transient depletion of SOX4 using pool siRNAs effectively reduced SOX4 protein levels (Fig. 2B), decreased cell proliferation, and reduced colony formation (Fig. 2B-2F), indicating that endogenous SOX4 was essential for cellular proliferation. Paradoxically, induction of SOX4 also reduced colony formation and cellular proliferation (Fig. 2G, H), suggesting that acute induction of SOX4 above endogenous levels imposes a growth constraint. This effect was also observed *in vivo,* as SOX4 induction resulted in significantly lower tumor weights and size compared with the control group (Fig. 2I-J).

**Fig. 2.**
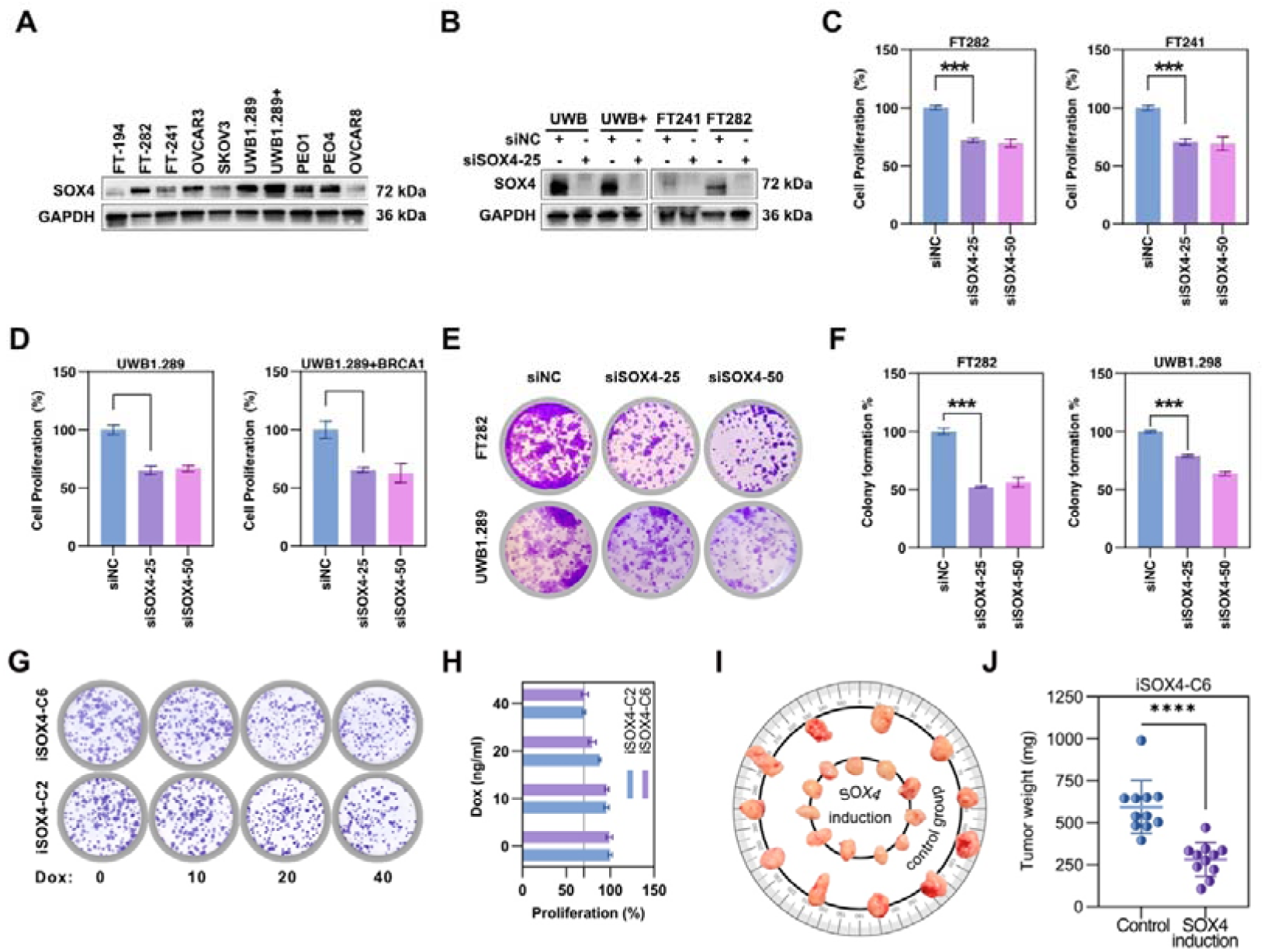
Effects of SOX4 depletion and induction on cell growth *in vitro* and *in vivo*. **(A)** Western blot analysis of SOX4 expression in fallopian tube epithelial and ovarian cancer cell lines. **(B)** Western blot analysis of SOX4 following transfection with SOX4-targeting siRNA (siSOX4) or non-targeting control siRNA (siNC) in the indicated cell lines. GAPDH was used as a loading control in (A) and (B). **(C, D)** Cell proliferation following SOX4 knockdown with 25 or 50 nM siSOX4 in FT282 and FT241 cells (C) and UWB1.289 and UWB1.289+BRCA1 cells (D), relative to siNC controls. **(E)** Representative colony formation assays following SOX4 knockdown in FT282 and UWB1.289 cells. **(F)** Quantification of colony formation shown in (E), expressed relative to siNC controls. **(G)** Representative colony formation assays of doxycycline-inducible SOX4 clones iSOX4-C6 and iSOX4-C2 treated with the indicated doxycycline concentrations. **(H)** Quantification of G. **(I, J)** Size and weight comparison of the iSOX4-C6 xenograft experiment comparing control and SOX4-induced tumors. **(J)** Tumor weights from control and SOX4-induction groups. ****P < 0.0001.

### Acute SOX4 overexpression sensitizes ovarian cancer cells to proteotoxic stress before adaptive recovery

To determine how cells respond to short-term versus sustained SOX4 elevation, we compared acute and chronic SOX4 induction in two doxycycline-inducible OVCAR8 clones, iSOX4-C2 and iSOX4-C6 (Fig. 3A). Acute SOX4 induction reduced colony formation in both clones as expected. Interestingly, following chronic SOX4 induction, clonogenic growth recovered to control levels in iSOX4-C6 cells and even increased in iSOX4-C2 cells (Fig. 3B, Fig. 3S. A-B). These findings suggested that cells maintained under sustained SOX4 expression can acquire an adaptive state that restores proliferative capacity and gains other tumor-promoting phenotypes. We next assessed intracellular protein aggregation, which could explain the initial growth restraints observed after SOX4 induction. SOX4 induction alone failed to increase PROTEOSTAT fluorescence (Fig. 3C); however, treatment with tunicamycin (an ER stress inducer) increased the PROTEOSTAT signal (Fig. 3D, E). In parental OVCAR8 cells, doxycycline did not produce a comparable increase in PROTEOSTAT fluorescence under the same treatment conditions (Fig. 3F, G), indicating that the increased protein aggregation was associated with SOX4 induction.

**Fig. 3.**
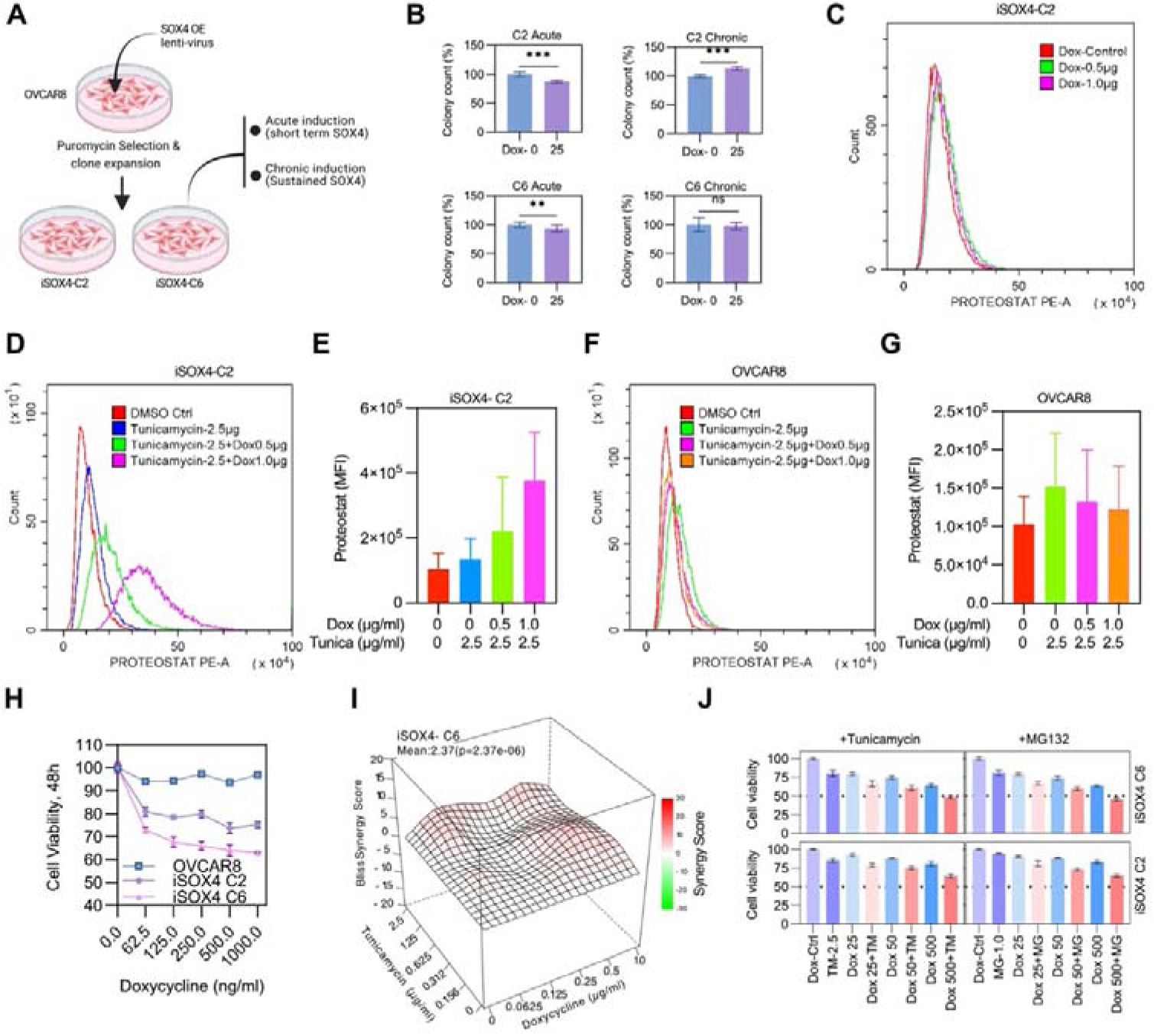
SOX4 induction is associated with proteotoxic stress sensitivity and adaptive recovery. **(A)** Schematic of doxycycline-inducible SOX4 OVCAR8 clones iSOX4-C2 and iSOX4-C6 generation. **(B)** Colony formation following acute or chronic SOX4 induction in iSOX4-C2 and iSOX4-C6 cells. Colony counts are expressed relative to the corresponding doxycycline-untreated controls. **(C)** Representative PROTEOSTAT flow cytometry histogram of iSOX4-C2 cells treated with 0.5-1.0 µg/ml doxycycline for 48 hours. **(D)** Representative PROTEOSTAT histograms of iSOX4-C2 cells treated with tunicamycin alone (2.5 µg/ml) or in combination with 0.5-1.0 µg/ml doxycycline for 48 hours. **(E)** Quantification of PROTEOSTAT mean fluorescence intensity (MFI) for the conditions shown in (D). **(F**) Representative PROTEOSTAT histograms of parental OVCAR8 (non-inducible) cells treated with tunicamycin alone or in combination with doxycycline. **(G)** Quantification of PROTEOSTAT MFI for the conditions shown in (F). **(H)** Cell viability of parental OVCAR8, iSOX4-C2, and iSOX4-C6 cells following 48 h treatment with the indicated doxycycline concentrations. **(I)** Bliss interaction landscapes for doxycycline and tunicamycin combinations in iSOX4-C6. Mean Bliss scores are indicated. **(J)** Cell viability of iSOX4-C6 and iSOX4-C2 cells following treatment with doxycycline alone or in combination with tunicamycin (µg/ml) or MG132 (µM) at the indicated concentrations. **P < 0.01; ***P < 0.001; ns, not significant.

Under this protein stress, SOX4 induction reduced cell viability, especially when combined with additional proteotoxic stress from tunicamycin or MG132, whereas parental OVCAR8 cells remained unaffected (Fig. 3H, K). Combination treatment with doxycycline and tunicamycin produced synergy scores in both inducible clones (Fig. 3I, Fig. 3S. C-D). Together, these findings indicate that forced elevation of SOX4 disrupts proteostasis (protein homeostasis), creating a vulnerability to proteotoxic stress. The recovery of clonogenic growth following sustained SOX4 induction further suggests that cells capable of maintaining elevated SOX4 can undergo adaptive recovery, restoring proliferative capacity despite the initial stress imposed by SOX4 overexpression (Fig. 3S. E).

### SOX4 induces redox remodeling that supports clonogenic adaptation

Having observed an initial proteotoxic stress response followed by adaptive recovery upon sustained SOX4 expression, we sought to define the molecular changes associated with this adaptation. Bulk RNA sequencing of iSOX4-C6 cells revealed differential expression of oxidative stress regulatory genes, including increased NOX4 and decreased SOD2 and SLC7A11 expression (Fig. 4A). Quantitative RT-PCR confirmed increased NOX4 expression to a physiological level following SOX4 induction, whereas siRNA-mediated SOX4 depletion significantly reduced NOX4 expression (Fig. 4B, C). Acute SOX4 induction produced a surge in intracellular ROS, whereas treatment with the antioxidant N-acetylcysteine (NAC) reduced it (Fig. 4D). We next asked whether ROS contributed to the adaptive recovery of clonogenic growth observed after sustained SOX4 induction. Treatment with either NAC or the mitochondria-targeted antioxidant Mito-TEMPO reduced colony formation in iSOX4-C2 and iSOX4-C6 cells (Fig. 4E–G). These findings suggested that SOX4 induction shifts cellular redox homeostasis toward a pro-oxidative state. The stronger suppression observed at higher antioxidant concentrations indicated that ROS at the sublethal concentration maintained clonogenic growth in SOX4-expressing cells. Altogether, ROS appears to contribute to the adaptive growth recovery of cells under sustained SOX4 expression, revealing a redox-dependent mechanism of adaptation to SOX4-induced stress.

**Fig. 4.**
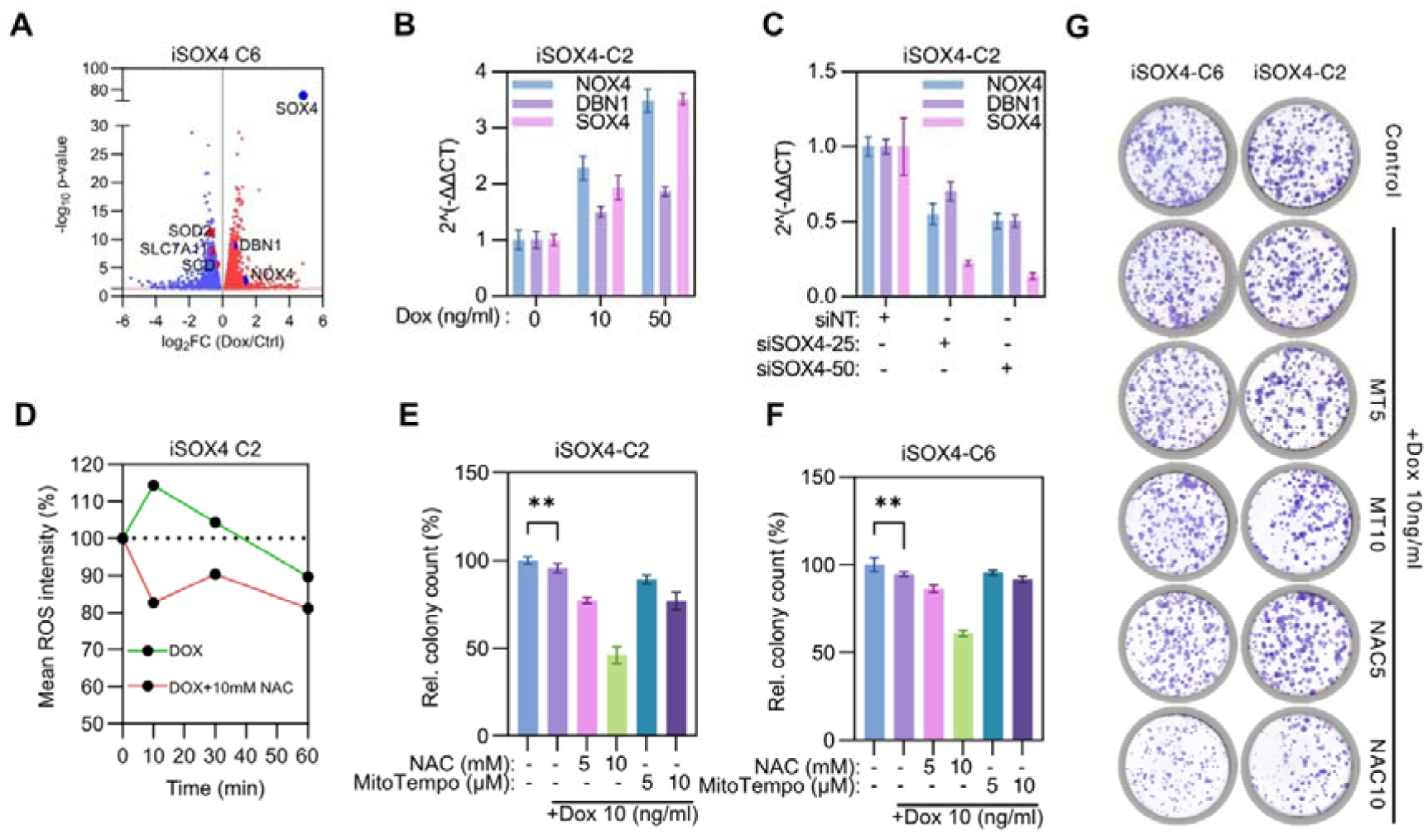
SOX4 induction alters redox homeostasis and supports adaptive growth recovery. **(A)** Volcano plot showing differentially expressed genes in doxycycline-induced versus control iSOX4-C6 cells. Selected genes associated with oxidative stress regulation, including NOX4, SOD2, SLC7A11, and SCD, are indicated. **(B)** Quantitative RT-PCR analysis of NOX4, DBN1, and SOX4 expression in iSOX4-C2 cells treated with the indicated doxycycline concentrations. Expression is shown as 2^−ΔΔCt relative to untreated controls. **(C)** Quantitative RT-PCR analysis of NOX4, DBN1, and SOX4 following transfection with non-targeting control siRNA (siNT) or SOX4-targeting siRNA at 25 or 50 nM. **(D)** Intracellular ROS levels in iSOX4-C2 cells following doxycycline induction in the presence or absence of 10 mM N-acetylcysteine (NAC). ROS intensity is expressed relative to the baseline value. **(E, F)** Relative colony formation of iSOX4-C2 **(E)** and iSOX4-C6 **(F)** cells following SOX4 induction in the presence of the indicated concentrations of NAC or Mito-TEMPO. (**G)** Representative colony formation assays corresponding to the conditions quantified in (E) and (F). **P < 0.01.

### SOX4 enhances single-cell motility and drives DBN1-dependent migration and invasion

Next, we asked whether SOX4 also promotes cancer-promoting phenotypes beyond its role in maintaining survival and proliferation (3–5, 21). Here, we focused on the effect of SOX4 on motility, migration, and invasion, all of which predispose STIC cells to detach from the fallopian tube mucosa and spread intraperitoneally, a unique clinical presentation associated with HGSC. Single-cell motility (Fig. 5 A-C) revealed heterogeneous behavioral states and changes in terms of cell movement and dynamics following SOX4 induction. SOX4 induction redistributed C20 cells from slower motility behaviors of groups 5 and 6 toward faster/intermediate behaviors of groups 2 and 4, consistent with enhanced single-cell motility (Fig. 5A-C). This shift was less pronounced in C21 cells following approximately one month of sustained SOX4 expression and was not evident in C24 cells after approximately 4 months of sustained expression. These findings indicate that SOX4-induced motility is evident during acute elevation and becomes attenuated with prolonged SOX4 expression. Transcriptomic profiling identified DBN1 among the genes increased following SOX4 induction (Fig. 4A). This study focused on DBN1 because it encodes the actin-binding protein Drebrin(22–24). Consistent with the RNA-seq data, DBN1 expression increased following SOX4 induction and decreased after SOX4 depletion (Fig. 4B, 4C). We used FT194 and FT33shp53 non-transformed fallopian tube epithelium-derived cells, which represent tubal precancerous lesions based on TP53 inactivation and aneuploidy profiles (Fig. 5S). SOX4 induction promoted transwell migration and invasion in both cell lines. Importantly, DBN1 depletion markedly reduced both migration and invasion in SOX4-induced cells, supporting a functional requirement for DBN1 in SOX4-driven behavior (Fig. 5 D-H). SOX4 induction in FT33shP53 cells was also accompanied by increased expression of fibronectin 1, vimentin, and N-cadherin, and decreased E-cadherin expression, consistent with the acquisition of a more motile and invasive phenotype (Fig. 5I). We then examined whether SOX4 regulates DBN1 expression and its associated cytoskeletal remodeling. SOX4 induction increased DBN1 protein expression and SOX4 depletion reduced it in fallopian tube epithelial cells (Fig. 6A-B). SOX4 induction in FT194 cells markedly increased filopodial length and was accompanied by prominent DBN1 localization along actin-rich cellular protrusions (Fig. 6C-E). Direct induction of DBN1 in OVCAR8 cells similarly increased filopodial length and produced prominent actin-rich protrusions (Fig. 6D, F, G). Together, these findings identify DBN1 as a SOX4-responsive cytoskeletal effector that contributes to SOX4-driven migration and invasion.

**Fig. 5.**
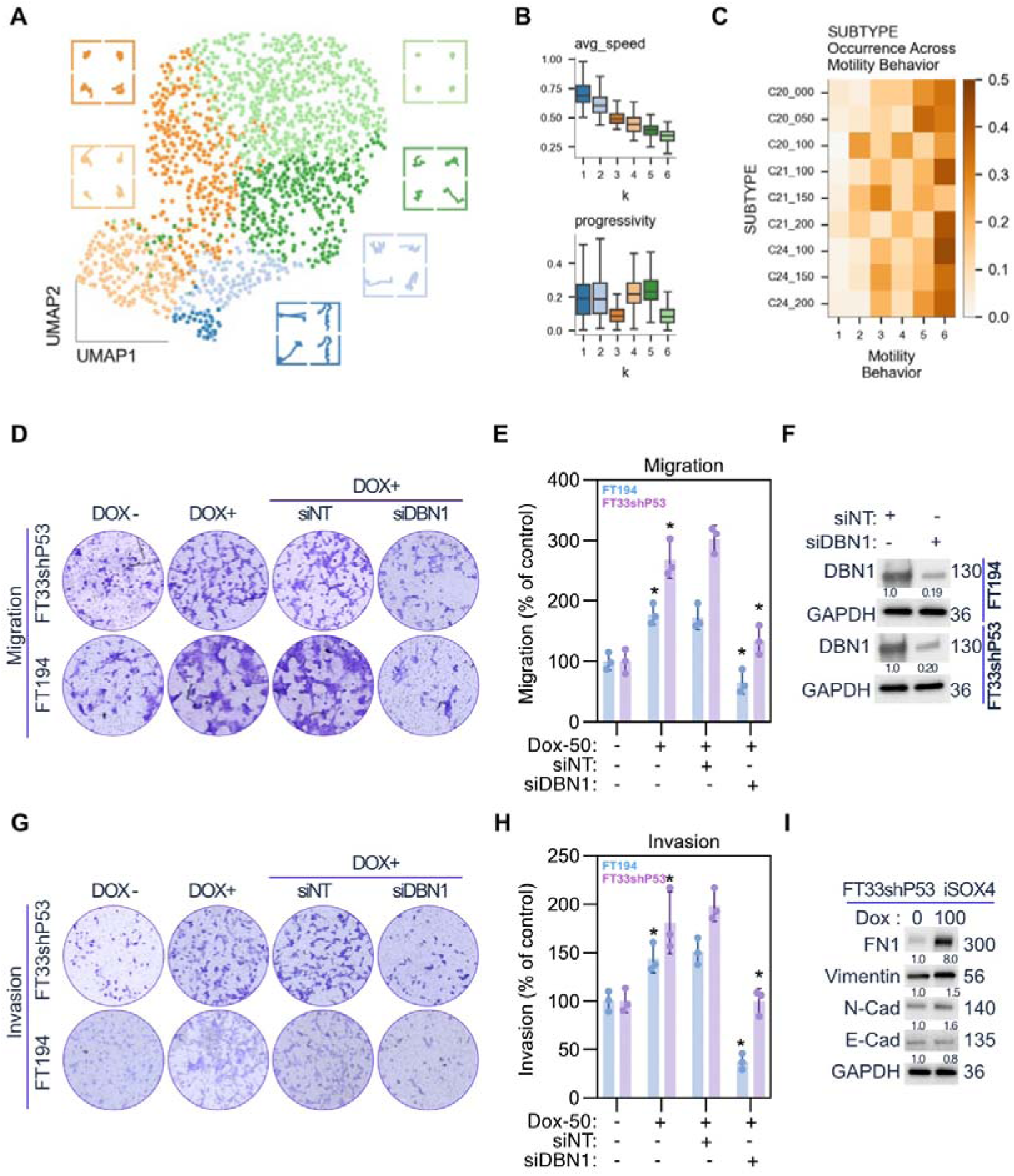
SOX4 promotes Single-cell motility states, DBN1-dependent motility, migration, and invasion. **(A)** UMAP visualization of single-cell trajectories from OVCAR8 iSOX4 clones showing six distinct motility behaviors, with representative trajectories for each behavior. **(B)** Average speed and progressivity of the six motility behaviors. **(C)** Heatmap showing the relative occurrence of each motility behavior across OVCAR8 iSOX4 clones and doxycycline conditions. C20 represents acute SOX4 induction, whereas C21 and C24 represent cells maintained under sustained SOX4 expression for approximately 1 and 4 months, respectively. C20 cells were analyzed at 0, 50, and 100 ng/mL doxycycline, whereas C21 and C24 cells were analyzed at 100, 150, and 200 ng/mL doxycycline. Higher color intensity indicates greater representation of the corresponding motility behavior. **(D)** Representative traditional transwell migration assays of FT33shP53 and FT194 cells following SOX4 induction and DBN1 depletion under the indicated conditions. **(E)** Quantification of transwell migration shown in (D), expressed as a percentage of the corresponding control. **(F)** Western blot analysis confirming siRNA-mediated DBN1 depletion in FT194 and FT33shP53 cells, molecularly resembling tubal precursor lesions. GAPDH was used as a loading control, and relative DBN1 expression values are indicated. **(G)** Representative transwell invasion assays of FT33shP53 and FT194 cells following SOX4 induction and DBN1 depletion under the indicated conditions. **(H)** Quantification of transwell invasion shown in (G), expressed as a percentage of the corresponding control. **(I)** Western blot analysis of fibronectin 1 (FN1), vimentin, N-cadherin (N-Cad), and E-cadherin (E-Cad) in FT33shP53 iSOX4 cells with or without doxycycline induction. GAPDH was used as a loading control, and relative protein expression values are indicated. *P < 0.05.

**Fig. 6.**
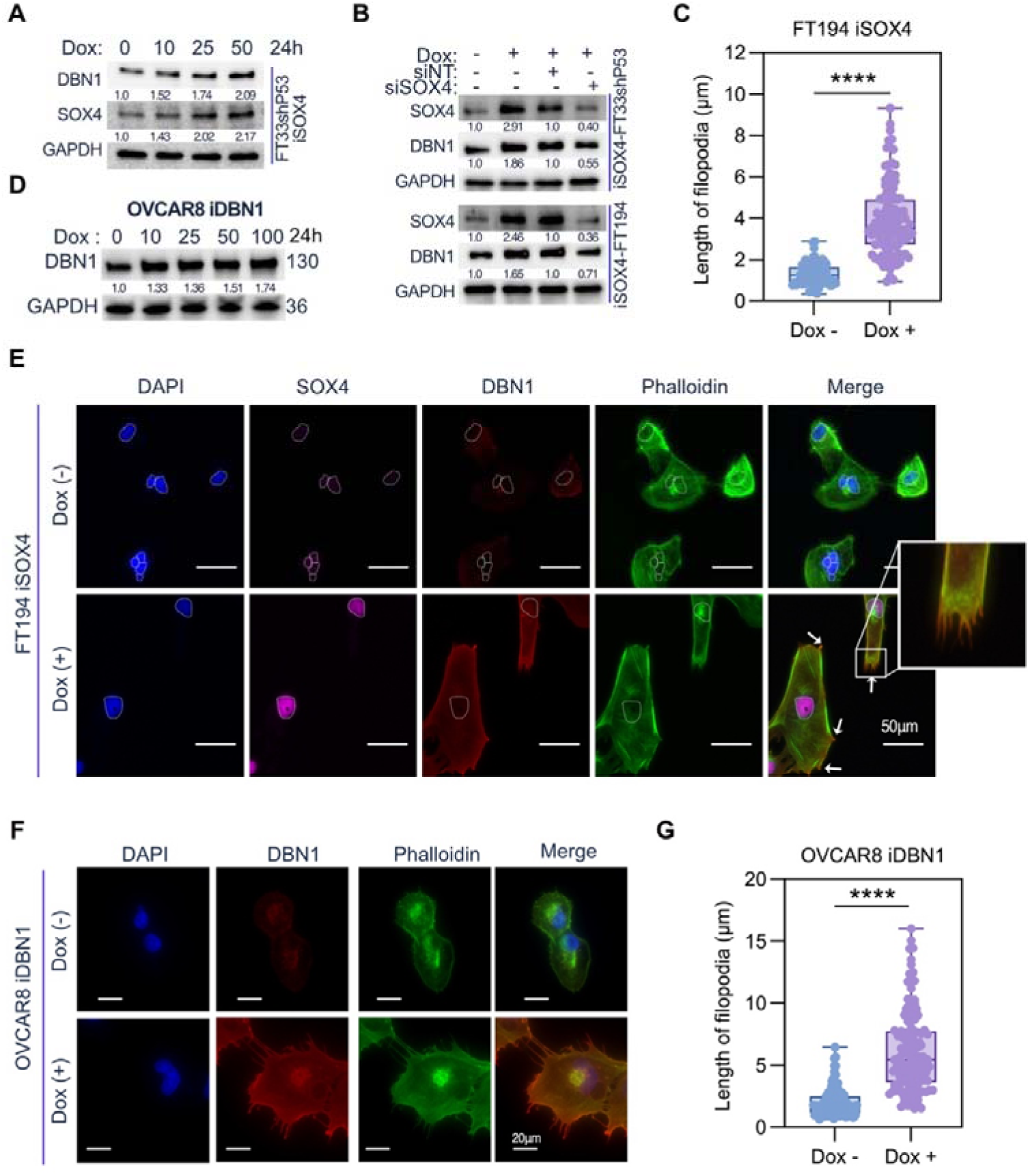
SOX4 and DBN1 expression and associated filopodial remodeling. **(A)** Western blot analysis of DBN1 and SOX4 in FT33shP53 iSOX4 cells following 24 h treatment with the indicated doxycycline concentrations. GAPDH was used as a loading control, and relative protein expression values are indicated. **(B)** Western blot analysis of SOX4 and DBN1 in FT33shP53 and FT194 iSOX4 cells following doxycycline induction and siRNA-mediated SOX4 depletion under the indicated conditions. GAPDH was used as a loading control, and relative protein expression values are indicated. **(C)** Quantification of filopodial length in FT194 iSOX4 cells with or without doxycycline induction. Each point represents an individual filopodium. **(D)** DBN1 expression in OVCAR8 iDBN1 cells following 24 h doxycycline treatment. **(E)** Representative immunofluorescence images of FT194 iSOX4 cells with or without doxycycline induction. SOX4 is shown in magenta, DBN1 in red, F-actin stained with phalloidin in green, and nuclei counterstained with DAPI in blue. Arrows indicate filopodia, and the boxed region is shown at higher magnification. Scale bar, 50 µm. **(F)** Representative immunofluorescence images of OVCAR8 iDBN1 cells with or without doxycycline induction. DBN1 is shown in red, F-actin stained with phalloidin in green, and nuclei counterstained with DAPI in blue. Scale bar, 20 µm. **(G)** Quantification of filopodial length in OVCAR8 iDBN1 cells with or without doxycycline induction. Each point represents an individual filopodium. ****P < 0.0001.

### DBN1 protein expression is enriched in BLAD STIC and the SOX4–DBN1 axis is activated in serous tubal precursor lesions

Based on the above data showing DBN1 as a functional mediator of SOX4-driven cytoskeletal remodeling, migration, and invasion, we examined whether this relationship was evident in ovarian precursor lesions, STICs. By comparing DBN1 expression across normal fallopian tube epithelium, STIC with a flat surface, STIC with a BLAD (budding, loosely attached and detached) surface, and HGSC using immunohistochemistry (Fig. 7A-C), we detected low DBN1 expression in normal fallopian tube epithelium and flat STIC, whereas BLAD STIC displayed substantially higher DBN1 immuno-intensity (Fig. 7B, C). DBN1 expression remained high in HGSC, showing membranous and cytoplasmic staining as well (Fig. 7C, D). Immunofluorescence highlighted co-localization of DBN1 and abnormal p53 expression in STIC epithelial cells, particularly in regions exhibiting BLAD morphology (Fig. 7E). In the TCGA ovarian serous carcinoma dataset(20), SOX4 and DBN1 expression showed a positive correlation (Pearson r = 0.42; Fig. 7F). Analysis of the previously generated spatial transcriptomic dataset of Ovarian Precancer Atlas also demonstrated a positive correlation between SOX4 and DBN1 expression across epithelial regions (Pearson r = 0.52, P = 2.72 × 10^−21^; n = 290; Fig. 7G)(2). Concordant SOX4 and DBN1 protein expression was also observed by immunohistochemistry in STIC tissue (Fig. 7H). Together, these findings extend the SOX4–DBN1 relationship from experimental models to human precursor lesions and HGSC tissues. The enrichment of DBN1 in BLAD STIC, together with its positive association with SOX4 across STIC and ovarian cancer transcriptomic datasets, supports a model in which SOX4–DBN1-mediated cytoskeletal remodeling accompanies the acquisition of budding, detachment, and invasive behavior during progression along the fallopian tube–HGSC continuum.

**Fig. 7.**
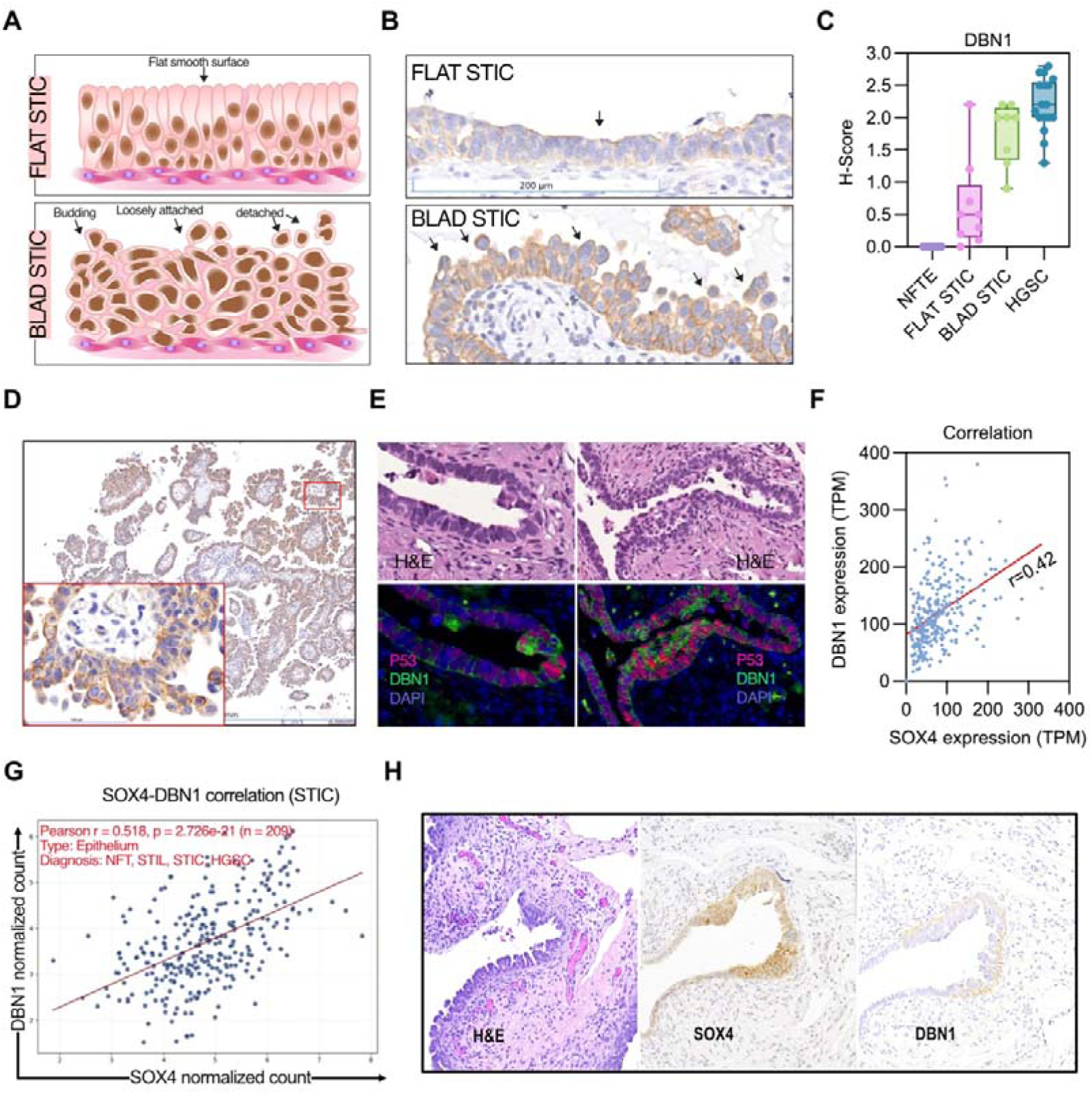
DBN1 expression in STIC and HGSC and its association with SOX4. **(A)** Schematic representation of flat serous tubal intraepithelial carcinoma (STIC) and budding, loosely attached, and detached (BLAD) STIC morphologies. **(B)** Representative DBN1 immunohistochemical staining in flat and BLAD STICs. Arrows in the upper panel indicate a smooth, cohesive lesion surface, whereas those in the bottom panel indicate budding or detached epithelial cells. **(C)** Quantification of DBN1 immunohistochemical H-score in normal fallopian tube epithelium (NFTE), flat STIC, BLAD STIC, and high-grade serous carcinoma (HGSC) specimens. Each point represents an individual tissue specimen. **(D)** Representative DBN1 immunohistochemical staining in HGSC; the boxed region is shown at higher magnification. **(E)** Representative H&E and immunofluorescence images of STIC lesions. p53 is shown in magenta, DBN1 in green, and nuclei counterstained with DAPI in blue. **(F)** Correlation between SOX4 and DBN1 transcript expression in the TCGA ovarian cancer dataset analyzed using UALCAN. Expression is shown as transcripts per million (TPM), and the Pearson correlation coefficient is indicated. **(G)** Correlation between SOX4 and DBN1 normalized expression in epithelial regions of normal fallopian tube (NFT), serous tubal intraepithelial carcinoma (STIC), and high-grade serous carcinoma (HGSC) from the spatial transcriptomic dataset. The Pearson correlation coefficient (r = 0.52), P-value (P = 2.73 × 10⁻²¹), and number of regions analyzed (n = 290) are indicated. **(H)** Representative H&E and immunohistochemical images of SOX4 and DBN1 expression in STIC tissue.

## Discussion

One of the most fundamental questions in cancer biology is to understand the molecular heterogeneity of precancerous lesions and to elucidate the mechanisms by which a small number of such precursors can ultimately progress to full-blown invasive carcinomas. The tubal paradigm of HGSC offers a unique disease model for such investigation. In this report, we provide new evidence that SOX4-expressing STICs acquire the capacity to increase motility, detachment, and subsequent dissemination, thereby facilitating the establishment of peritoneal carcinomatosis. Our results have several biological and translational implications and serve as the foundation for future clinical correlation with patients’ outcomes.

First, in addition to the known roles of SOX4 in promoting cellular proliferation in transformed cells(9, 25), we identified a new mechanism explaining why some STIC precursor cells are prone to dissemination in women with HGSCs. This view was supported by the finding that activation of the SOX4-DBN1 axis enhanced cellular motility in cell models, and that DBN1 was expressed in STICs exhibiting morphological aggressiveness, including budding and detachment of STIC cells, either individually or in small spheroids, on tissue sections. The DBN1-encoded protein, Drebrin-1, is an actin-binding protein that coordinates interactions between F-actin and microtubules. DBN1 localizes to actin-rich cellular protrusions, including filopodia, where it can regulate cell shape and directional movement(24, 26). Originally discovered in neuronal cells, DBN1 has also been implicated in cancer invasion(22, 27, 28). In prostate cancer cells, DBN1 localizes with actin filaments and dynamic microtubules within filopodia of invading cells, while genetic depletion of DBN1 reduces invasion and DBN1 overexpression enhances invasive activity(23). In addition, SOX4 and DBN1 expression were positively correlated in both STIC spatial transcriptomic data and the TCGA ovarian cancer dataset. The convergence of these tissue observations with our functional studies supports a model in which SOX4–DBN1-mediated cytoskeletal remodeling represents one route through which altered tubal epithelial cells acquire disseminating properties.

Second, our finding may serve as a foundation for developing a clinically useful test to identify STICs with a higher potential to disseminate after salpingectomy, a surgical procedure to remove the fallopian tubes either in the setting of risk reduction for HGSC in high-risk women or as an opportunity to access and excise the tubes during other intra-abdominal operations. After risk-reducing bilateral salpingo-oophorectomy, women still face a residual risk of developing primary peritoneal HGSC, with a cumulative residual risk estimated at 4% over 20 years(29). A meta-analysis of women diagnosed with STICs in the absence of gynecologic cancer at the time of salpingectomy showed that more than 25% eventually develop disseminated HGSC after 10 years(30). These clinical correlative studies indicate that microscopic STICs or incipient HGSCs on the tubal mucosa may escape routine pathology diagnosis due to limited sampling from paraffin tissue blocks, and that STICs are biologically heterogeneous, with some having the potential to spread aggressively from *in situ* lesions. Our data suggest that overexpression of SOX4 and DBN1 may promote STIC cells to detach from the STIC surface and survive anoikis in peritoneal fluids before implanting in peritoneal tissues and organs, such as the omentum and bowel wall. Previous multi-omic studies also report several molecular changes associated with an increased risk of STIC cells developing peritoneal carcinomatosis, including amplification of *CCNE1* and *MYC*, expression of IGFBP2, and specific promoter methylation patterns in tubal precursor lesions(18, 19). These markers, together with upregulation of SOX4 and DBN1, warrant testing to assess their correlation with clinical outcomes in future STIC cohorts with long-term follow-up data.

Third, our results indicate that although tumor progression is propelled by the accumulation of cancer-associated molecular alterations, these pro-oncogenic events are, in fact, limiting steps that inherently retard tumor formation early in tumor initiation due to oncogene (or tumor-suppressor)-induced apoptosis or cell cycle arrest. As the tumor progresses, the clones that adapt to the stress survive, continue proliferating, and acquire novel molecular changes to further advance tumor development. For example, acute expression of mutant *BRAF^V600E^* in non-transformed cells induced oncogenic stress, manifested as DNA damage and growth arrest, via activation of the pCHK2-p53-p21 pathway(31). However, longer exposure to mutant *BRAF* conferred tumor-promoting phenotypes, such as up-regulation of GLUT1, which contributes to the enhanced glucose metabolism that is essential for tumor cells. Alongside oncogenic mutations, genomic instability as manifested by aneuploidy characterizes many types of solid tumors, including HGSC and its precursor, STIC, and can impose a substantial fitness cost by disrupting proteostasis (protein homeostasis) and activating cellular stress responses(32–36). Experimental induction of chromosomal instability in fallopian tube epithelial cells has been shown to activate the unfolded protein response, increase proteotoxic stress, and sensitize transformed cells to proteasome inhibition(32).

Fourth, our findings may point to how SOX4 elevation leads to cellular stress and how STIC cells adapt to this change. Induction of SOX4 expression reduces proteotoxic tolerability probably because exaggerated transcriptional reprogramming downstream of SOX4 increases the burden on protein synthesis and processing. A similar mechanism has been demonstrated for MYC, in which elevated anabolic and translational activity generates cellular stress and creates dependence on adaptive mechanisms including ER stress-mediated autophagy, ATF4 signaling, and translational restraint(37, 38). This observation may have translational relevance to SOX4-high precursor cells in the fallopian tube. Because SOX4 elevation is already detectable at the STIC stage, future studies can explore a therapeutic interception window during which SOX4-high precursor cells may be preferentially vulnerable to further perturbation of protein homeostasis. Our findings suggesting that redox remodeling contributes to adaptation following SOX4-induced stress are interesting. Although SOX4 elevation created a pro-oxidative state, reducing ROS with antioxidants did not revert the growth arrest; instead, it further compromised clonogenic recovery, suggesting that this redox state may support cellular adaptation. This is consistent with the dual role of reactive oxygen species in cancer. While excessive oxidative stress can be detrimental, controlled and appropriate ROS levels can support proliferation, survival, metabolic adaptation, and tumor progression(39). Taken together, the emergence of molecular genetic alterations, together with the activation of cancer-promoting pathways, including SOX4 upregulation, has a “double-edged sword” effect: it can enhance tumor progression but imposes an initial fitness cost that the transforming cells must first overcome to become adaptive. Although the above results provide new insights into the pathogenesis of HGSC, this study has several technical limitations. The doxycycline-inducible system may not fully capture the magnitude or kinetics of endogenous SOX4 elevation during STIC evolution. Direct measurements of translation, unfolded protein response signaling, chaperone dependence, proteasomal activity, and autophagic flux are needed to understand proteostatic vulnerability after SOX4 induction. Furthermore, although DBN1 is required for a substantial component of SOX4-driven migration and invasion, it remains unknown whether DBN1 is a direct transcriptional target of SOX4.

In conclusion, this study identified SOX4 as a key transcriptional regulator that promotes tumor progression during the early development of HGSC in the fallopian tubes. To manifest the tumor-promoting functions of SOX4, including proliferative and motile activities, non-transformed tubal epithelial cells need to tolerate the SOX4-induced proteostatic stress in the early phase before adaptation. Moreover, SOX4-dependent DBN1 induction promotes cytoskeletal remodeling, migration, and invasion. Together, these findings link SOX4-associated stress adaptation with acquisition of invasive properties and suggest distinct vulnerabilities that may emerge during STIC progression.

## List of abbreviations

SOX4: SRY-Box Transcription Factor 4
DBN1: Drebrin 1
STIC: Serous Tubal Intraepithelial Carcinoma
HGSC: High-Grade Serous Carcinoma
ROS: Reactive Oxygen Species
NOX4: NADPH Oxidase 4
EMT: Epithelial–Mesenchymal Transition
DEGs: Differentially Expressed Genes
RNA-seq: RNA Sequencing
TCGA: The Cancer Genome Atlas

## Acknowledgments

The authors thank Dr. Ronny Drapkin, Perelman School of Medicine at the University of Pennsylvania, for providing the fallopian tube epithelial cell lines.

## Authors’ contributions

J. Mandal: Conceptualization, data curation, formal analysis, funding acquisition, investigation, methodology, validation, visualization, writing–original draft, writing–review and editing. B. Hayward-Piatkovskyi: Investigation, formal analysis, writing–review and editing. T.-Y. Chang: Investigation, formal analysis, writing–review and editing. M.M. Rana: Investigation, formal analysis, writing–review and editing. A. Fennell: Investigation, formal analysis. N. Sivakumar: Investigation, formal analysis. J.M. Phillip: Investigation, formal analysis, writing–review and editing. T.-L. Wang: Investigation, formal analysis, resources, writing–review and editing. I.-M. Shih: Conceptualization, funding acquisition, project administration, resources, supervision, writing–review and editing. All authors have read and approved the final manuscript.

## Availability of data and materials

Not applicable

## Ethics approval and consent to participate

Not applicable

## Consent for publication

Not applicable

