## Supplementary material for "SOX4 Drives DBN1-Dependent Cytoskeletal Remodeling and Dissemination in Ovarian Precancerous Lesions": Supp figures and methods

[ishih@jhmi.edu](mailto:ishih@jhmi.edu)

Jayaprakash Mandal, PhD

[jmandal1@jhmi.edu](mailto:tlw@jhmi.edu)

**SUPPLEMENTARY MATERIALS**

**This includes supplementary figures, and common materials & methods.**

**Figure 1S**

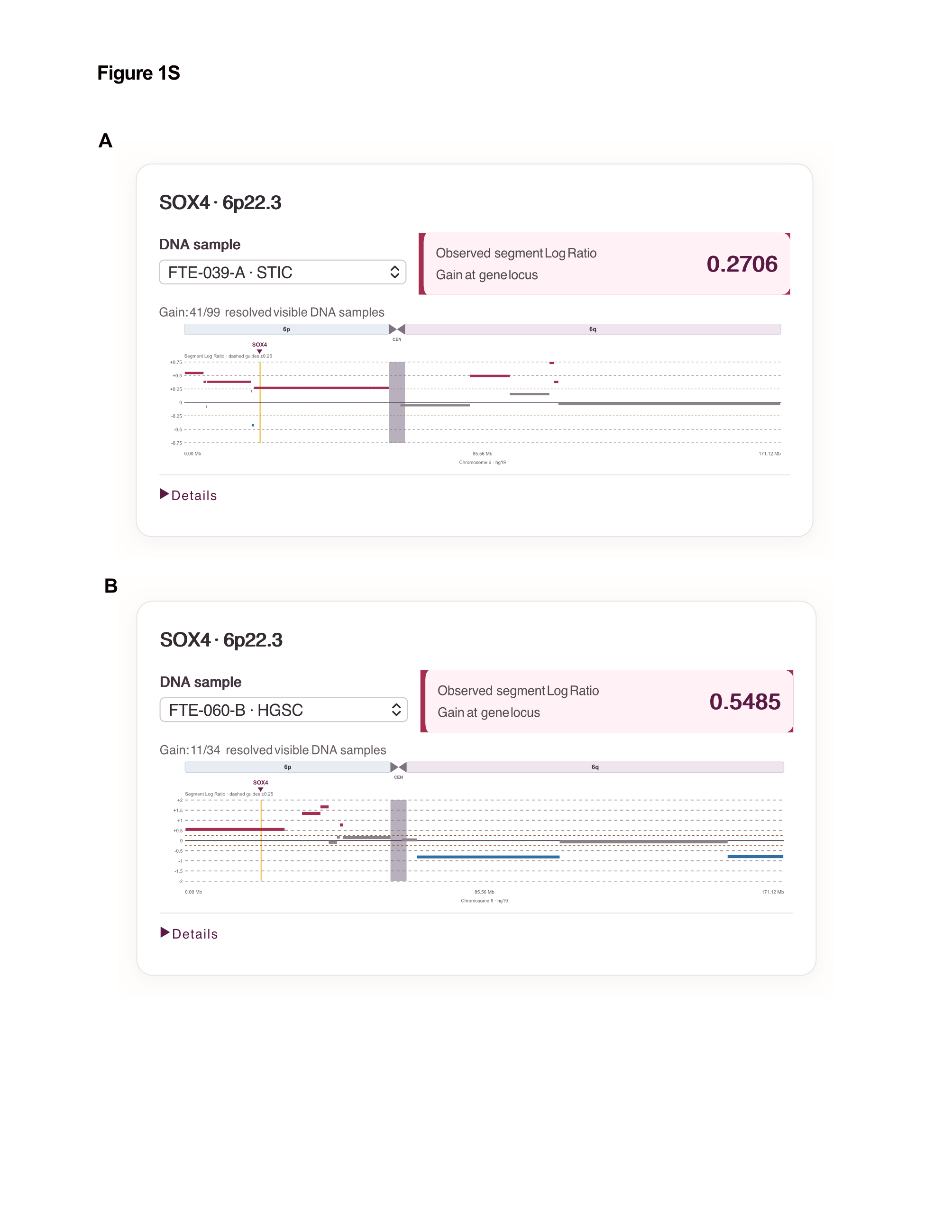

**Fig 1S.** **Representative DNA copy-number gains at the SOX4 locus in STIC and HGSC.** (A, B) Representative chromosome 6 DNA copy-number profiles showing gain at 6p22.3, encompassing *SOX4*, in (A) serous tubal intraepithelial carcinoma (STIC; FTE-039-A) and (B) high-grade serous carcinoma (HGSC; FTE-060-B). The observed segment log ratios at the *SOX4* locus were 0.2706 and 0.5485, respectively. Copy-number gain was defined as a segment log ratio >0.25. Data were obtained from the Ovarian Pre-cancer Atlas.

**Figure 2S**

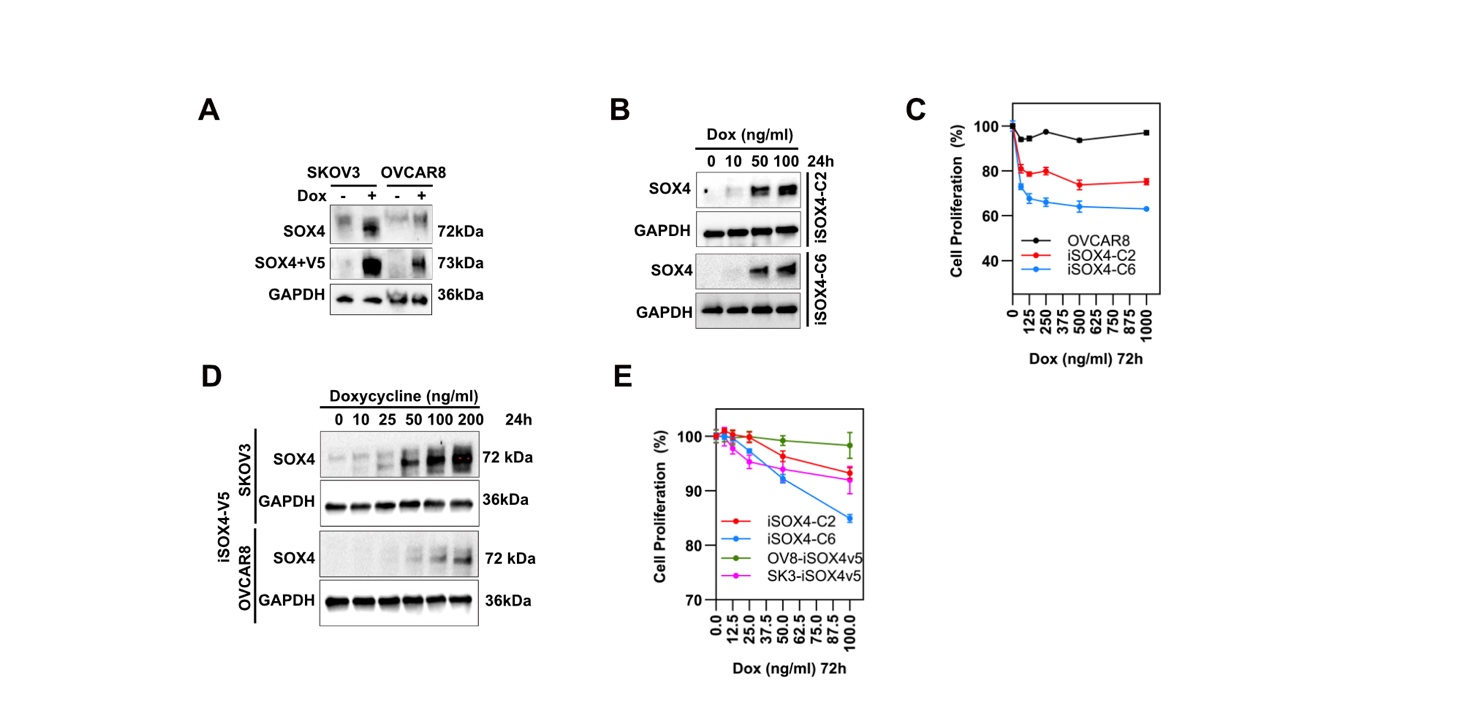

**Fig. 2S. Validation of doxycycline-inducible SOX4 expression and effects on cell proliferation.**

(A) Western blot analysis of SOX4 and V5-tagged SOX4 in SKOV3 and OVCAR8 cells with (100ng/ml) or without doxycycline treatment for 24 hours. (B) Western blot analysis of SOX4 expression in iSOX4-C2 and iSOX4-C6 cells following 24 hours treatment with the indicated doxycycline concentrations. (C) Cell proliferation of parental OVCAR8, iSOX4-C2, and iSOX4-C6 cells following 72 hours treatment with the indicated doxycycline concentrations. (D) Western blot analysis of SOX4 in doxycycline-inducible V5-tagged SOX4 SKOV3 and OVCAR8 cells following 24 h treatment with the indicated doxycycline concentrations. (E) Cell proliferation of iSOX4-C2, iSOX4-C6, OVCAR8-iSOX4-V5, and SKOV3-iSOX4-V5 cells following 72 h treatment with the indicated doxycycline concentrations. GAPDH was used as a loading control in (A), (B) and (D).

**Figure 3S**

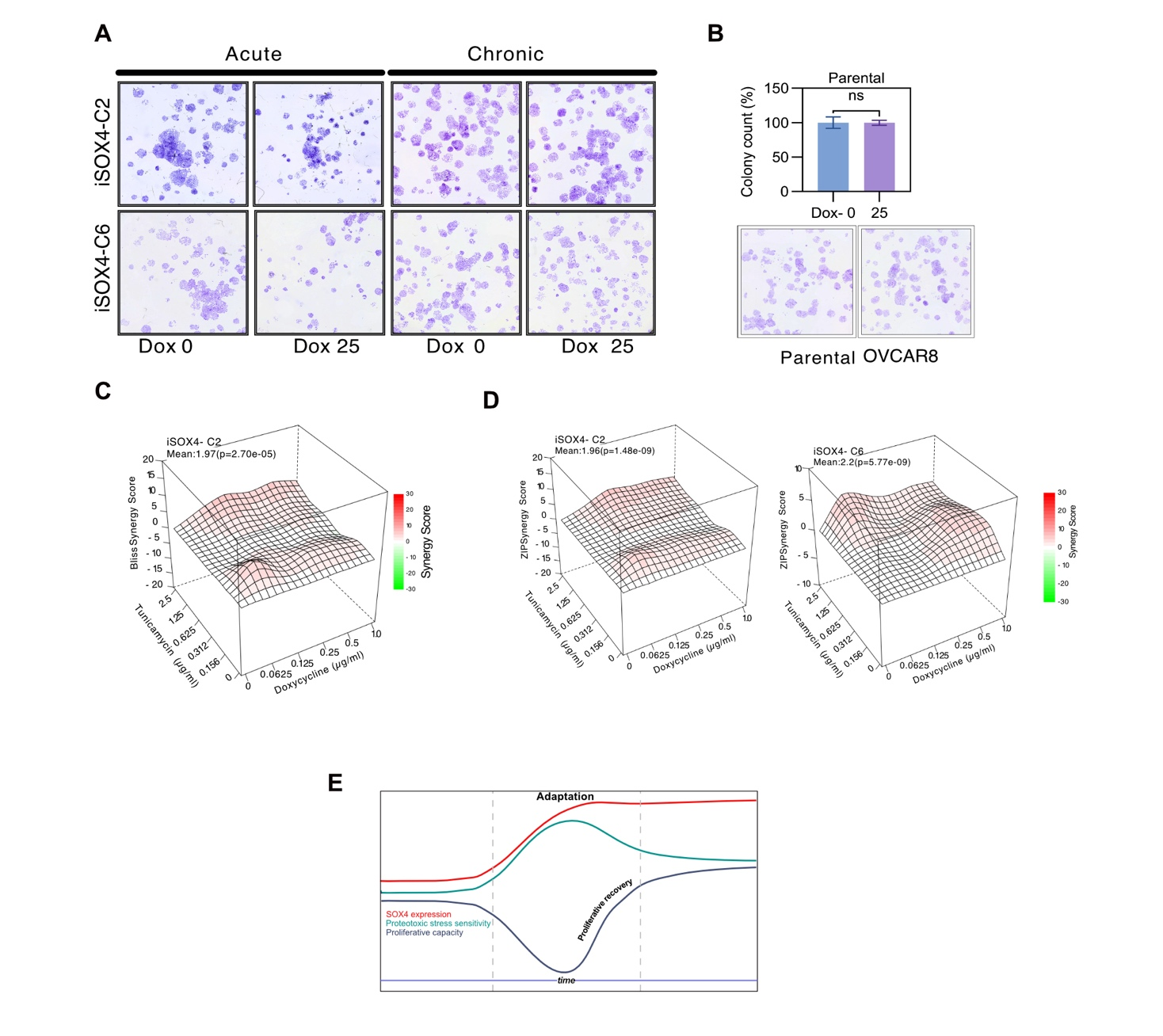

**Fig. 3S. Clonogenic response to acute and chronic SOX4 induction and synergy analysis of doxycycline–tunicamycin interactions.**

(A) Representative colony formation assays of iSOX4-C2 and iSOX4-C6 cells following acute or chronic SOX4 induction with the indicated doxycycline concentrations (ng/ml). (B) Quantification and representative colony formation images of parental OVCAR8 cells treated with the indicated doxycycline concentrations(ng/ml).  Colony counts are expressed relative to untreated controls. (C, D) Bliss (C) and ZIP (D) synergy landscapes for doxycycline and tunicamycin combination treatment in iSOX4-C2 and iSOX4-C6 cells. Mean Bliss or ZIP synergy scores are indicated. ns, not significant. (E) Summary of the findings above.

**Figure 4S**

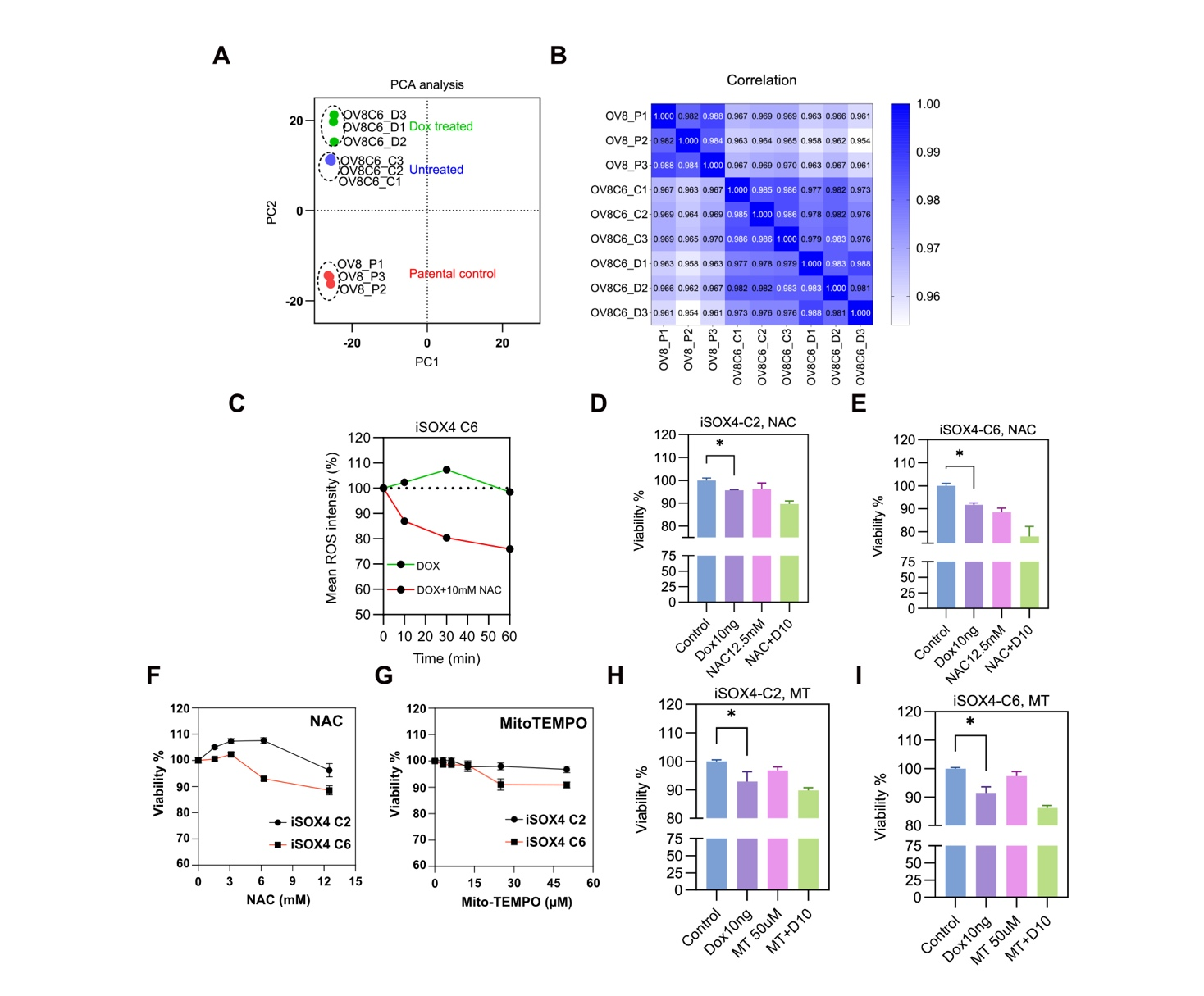

**Fig. 4S. RNA-seq quality assessment and effects of antioxidant treatment on ROS and cell viability.**

(A) Principal component analysis (PCA) of RNA-seq samples from parental OVCAR8 cells (Parental control), untreated iSOX4-C6 cells (untreated), and doxycycline-treated iSOX4-C6 cells (Dox treated), with three biological replicates per group. (B) Pearson correlation matrix showing pairwise correlation among the RNA-seq samples. (C) Intracellular ROS levels in iSOX4-C6 cells following doxycycline induction in the presence or absence of 10 mM N-acetylcysteine (NAC). ROS intensity is expressed relative to baseline. (D, E) Cell viability of iSOX4-C2 (D) and iSOX4-C6 (E) cells following treatment with doxycycline, NAC, or the indicated combination. (F, G) Cell viability of iSOX4-C2 and iSOX4-C6 cells treated with the indicated concentrations of NAC (F) or Mito-TEMPO (G). (H, I) Cell viability of iSOX4-C2 (H) and iSOX4-C6 (I) cells following treatment with doxycycline, Mito-TEMPO, or the indicated combination. *P < 0.05.

**Figure 5S**

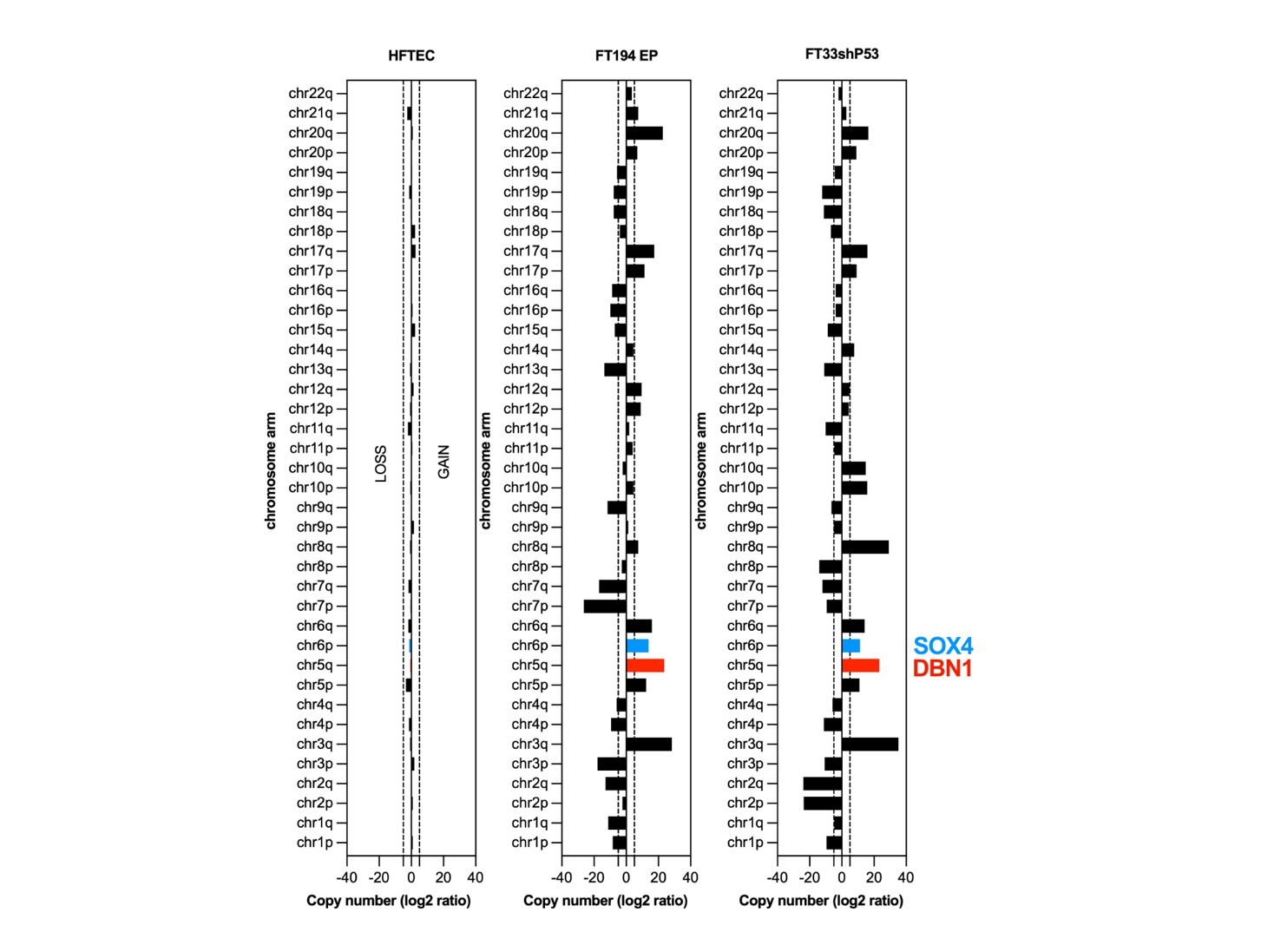

**Fig. 5S. Copy-number alterations in fallopian tube-derived cell models.** Chromosome-arm copy-number profiles of normal human fallopian tube epithelial cells (HFTEC), FT194, and FT33shP53 cells determined by RealSeqS. Copy-number gains and losses across chromosome arms are shown relative to HFTEC. Chromosome arms containing *SOX4* and *DBN1* are highlighted in blue and red, respectively. FT194 and FT33shP53 cells show widespread chromosome-arm gains and losses compared with normal HFTEC.

**SUPPLEMENTARY MATERIALS AND METHODS:**

**Western blot analysis**

Western blot analysis was performed as described previously(1, 2). Whole-cell lysates were prepared using ice-cold RIPA buffer (Cell Signaling Technology [CST], Cat. No. 9806) supplemented with protease/phosphatase inhibitor cocktail (CST, Cat. No. 5872) and clarified by centrifugation at 12,000 rpm for 12 min at 4°C. Proteins were separated by SDS-PAGE using 4–15% Mini-PROTEAN TGX precast gels (Bio-Rad) and transferred onto 0.2 µm polyvinylidene difluoride membranes. Membranes were blocked with 5% bovine serum albumin for 1 h at room temperature and incubated overnight at 4°C with primary antibodies against SOX4 (Santa Cruz Biotechnology, 1:1000, Cat. No. sc-518016, RRID: AB_2889356), GAPDH (Santa Cruz Biotechnology, 1:3000, Cat. No. sc-47724, RRID: AB_627678), DBN1 (Sigma-Aldrich, 1:1000, Cat. No. HPA051452, RRID: AB_2681489), V5 (CST, 1:1000, Cat. No. 13202, RRID: AB_2687461), fibronectin 1 (CST, 1:1000, Cat. No. 26836, RRID: AB_2924220), vimentin (CST, 1:1000, Cat. No. 5741, RRID: AB_10695459), N-cadherin (CST, 1:1000, Cat. No. 13116, RRID: AB_2687616), and E-cadherin (CST, 1:1000, Cat. No. 3195, RRID: AB_2291471). After three washes with Tris-buffered saline containing 0.1% Tween 20, membranes were incubated with the appropriate horseradish peroxidase-conjugated secondary antibodies for 1 h at room temperature. Immunoreactive bands were detected by enhanced chemiluminescence using Clarity Western ECL Blotting Substrate (Bio-Rad).

**Immunofluorescence on tissues**

**In immunofluorescence,** FFPE tissue sections were incubated with primary: SOX4 antibody (Abcam, Cat. No. ab243041, RRID: AB_3083741), p53 antibody (Abcam, Cat. No. ab1101, RRID: AB_297667; 1:500), or DBN1 antibody (Abcam, Cat. No. ab11068, RRID: AB_2230303; 1:300) for 2 h at room temperature. Appropriate anti-mouse or anti-rabbit fluorescent secondary antibodies were applied for 1 h at room temperature in the dark. For cyclic immunofluorescence, bound antibodies were removed between staining cycles using the VectaPlex™ Antibody Removal Kit (Vector Laboratories, Cat. No. VRK-1000). Nuclei were counterstained with DAPI (1 µg/mL) for 10 min, and sections were mounted and imaged using a KEYENCE BZ-X810 fluorescence microscope. We also performed cell line-based immunofluorescence. In this assay, cells seeded at 10,000 cells per well in 8-well Nunc Lab-Tek II Chamber Slides (Thermo Scientific, Cat. No. 154534) were treated with doxycycline (Dox) or control for 48 h. At the endpoint, cells were fixed with 4% paraformaldehyde for 15 min at room temperature, washed with PBS, and permeabilized with 0.2% Triton X-100 for 10 min. After blocking with 2% BSA in PBS for 30 min, cells were incubated overnight at 4°C with SOX4 antibody (Santa Cruz Biotechnology, clone B-7, Cat. No. sc-518016, RRID: AB_2889356; 1:50) and DBN1 antibody (Sigma-Aldrich, Cat. No. HPA051452, RRID: AB_2681489; 1:500) diluted in 1% BSA. Following PBS washes, cells were incubated for 1 h at room temperature in the dark with Alexa Fluor 647-conjugated anti-mouse IgG for SOX4 detection and Alexa Fluor 555-conjugated anti-rabbit IgG for DBN1 detection. For F-actin visualization, cells were stained with Alexa Fluor 488 phalloidin (Invitrogen, Cat. No. A12379; 1:400) together with DAPI for 15 min at room temperature. Slides were washed, mounted, and imaged using a KEYENCE BZ-X810 fluorescence microscope. Filopodial lengths were quantified using ImageJ software.

**Transwell migration and invasion assays**

Cell migration and invasion were assessed using Transwell inserts (Corning, Cat. No. 3422). FT194 iSOX4 and FT33shP53 iSOX4 cells were treated with 50 ng/mL doxycycline (Dox) or control, with siNT or siDBN1 transfection where indicated. Cells were serum-starved for 4–6 h, trypsinized, washed twice with serum-free medium, and resuspended at 5 × 10⁵ cells/mL. A total of 5 × 10⁴ cells in 100 µL serum-free media were seeded into the upper chamber, and 600 µL complete medium was added to the lower chamber. For migration assays, uncoated inserts were incubated for 16–18 h at 37°C with 5% CO₂. For invasion assays, inserts were coated with Cultrex Reduced Growth Factor Basement Membrane Extract, Type 2, (R&D Systems, Cat. No. 3533-010-02; 1.5 mg/mL), allowed to solidify, rehydrated, and incubated with cells for 24 h. Non-migrated or non-invaded cells were removed from the upper surface of the membrane. Cells on the lower surface were fixed with methanol for 15 min and stained with 0.1% crystal violet for 20 min at room temperature. Membranes were rinsed, air-dried, and imaged with a KEYENCE BZ-X810 microscope. Cells were counted in three randomly selected fields per insert, with each condition performed in triplicate.

**ROS detection assay**

Intracellular reactive oxygen species (ROS) were measured using CellROX™ Deep Red Reagent (Invitrogen, Cat. No. C10422). iSOX4-C2 and iSOX4-C6 cells were treated with doxycycline (MCE, Cat. No. HY-N0565; 1 µg/mL) for 0, 10, 20, 30, 40, 50, or 60 min. For the doxycycline plus NAC group, N-acetylcysteine (NAC; MCE, Cat. No. HY-B0215; 10 mM) was added 30 min before each corresponding doxycycline endpoint. At each time point, the treatment medium was removed and replaced with medium containing CellROX Deep Red (5 µM) for 30 min at 37°C. Cells were then processed for flow cytometric analysis using a CytoFLEX S flow cytometer (Beckman Coulter). Data were analyzed using CytExpert software, and ROS levels were expressed as mean ROS intensity (%).
